# Amyloid and caveolin-1 remodel the aging hippocampal proteome in Alzheimer’s disease

**DOI:** 10.64898/2026.12.13.773756

**Authors:** Deepika Patel, Wenping Li, Aman Aggarwal, K. R. Sabitha, Roshan Javanshad, Aashutosh Shetti, Takashi Saito, Takaomi C Saido, Caitlin Shannon Latimer, Stephanie M. Cologna, Orly Lazarov

**Affiliations:** Department of Anatomy and Cell Biology, University of Illinois Chicago, Chicago, IL, USA; Department of Chemistry, University of Illinois Chicago, Chicago, IL, USA; SciKal Research, Chicago, IL, USA; Department of Neuropathology, Graduate School of Medicine, The University of Tokyo, Bunkyo-ku, Tokyo, Japan; Laboratory for Proteolytic Neuroscience, RIKEN Center for Brain Science, Wako-shi, Saitama, Japan; UW Biorepository and Integrated Neuropathology (BRaIN) Lab, Department of Laboratory Medicine and Pathology, University of Washington, Seattle, WA, USA

**Keywords:** Amyloid precursor protein, Caveolin-1, Alzheimer’s disease, Hippocampus, Proteomics

## Abstract

**INTRODUCTION:** Alzheimer’s disease (AD) is a neurodegenerative disorder characterized by progressive memory loss and cognitive decline. The hallmarks of AD are amyloid deposits and neurofibrillary tangles in the hippocampal formation and cortex. Caveolin-1 (CAV1) is the structural protein of caveolae and a scaffold that mediates signaling at the plasma membrane. CAV1 levels were shown to decline in patients and mouse models of type-2-diabetes, a risk factor of AD, and this decline correlates with the presentation of amyloidosis. On the other hand, CAV1 is elevated in postmortem brains of AD. Its genetic removal accelerates neurodegenerative phenotypes in mice, but what CAV1 contributes to the diseased brain proteome has not been tested.

**METHODS:** To address this, we quantified the hippocampal proteome of wild-type, *App*^NL-G-F/NL-G-F^ knock-in (APPKI) and *App*^NL-G-F/NL-G-F^;*Cav1*^−/−^ (APPKI_CAV1KO) mice at 6 and 12 months, and of post-mortem human AD hippocampus.

**RESULTS:** We observe that age-dependent alterations in the hippocampal proteome, manifested by synaptic structure and transmission, mitochondrial function and stress response, are altered in the APPKI and exacerbated in the absence of CAV1, suggesting synergistic effects. In addition, CAV1 deletion remodels a non-overlapping collection of proteins such as extracellular matrix organization and scavenger-receptor pathways.

**DISCUSSION:** This study suggests that CAV1 operates in an APP-dependent and -independent manner, and plays a role as a modifier of APP-associated hippocampal vulnerability in AD.

## 1 BACKGROUND

Alzheimer’s disease (AD) is a progressive neurodegenerative disorder characterized by the accumulation of amyloid-β (Aβ) plaques and neurofibrillary tangles in select brain regions, most notably the hippocampus [1]. Central to AD pathogenesis is the abnormal processing of amyloid precursor protein (APP), which yields neurotoxic species of Aβ and has profound effects on synaptic integrity, network connectivity and neuronal survival [2]. The amyloid cascade hypothesis suggests that Aβ accumulation is the initiating event following which tau pathology, synapse loss and neurodegeneration take place [3,4]. Therefore, identifying the effectors that couple amyloid to synaptic loss is central to extending the current therapeutic approach.

APP trafficking is clathrin-dependent [5,6], an observation that was supported by the identification of a polymorphism in the clathrin adaptor PICALM that alters the risk of AD [7]. Recent evidence indicates that alterations in membrane microdomain proteins, particularly Caveolin-1 (CAV1), further modulate APP processing and neurodegenerative mechanisms [8–11]. Caveolin-3 is largely muscle-restricted and caveolin-2 is unstable without caveolin-1 [12]. CAV1, the principle structural protein of caveolae, has been implicated in regulating membrane trafficking, cholesterol homeostasis, signal transduction, and synaptic plasticity [10,13]. Caveolae are smooth invaginations of the plasma membrane that form a subdomain of lipid rafts. Endocytosis of rafts is clathrin-independent. APP and its cleavage enzymes BACE1 and γ-secretase have been shown to be located in lipid rafts [14,15]. Notably, loss of CAV1 expression accelerates aging and induces AD-like neuropathological changes, including enhanced amyloid deposition and synaptic deficits [8–10,16]. CAV1 expression is reduced in the brains of individuals with type 2 diabetes mellitus (T2DM) and inversely correlates with β-amyloid burden, suggesting a role in amyloidogenic pathways. Furthermore, loss of CAV1 is associated with enhanced APP processing, tau pathology, and cognitive deficits, while restoration of CAV1 mitigates these features [8]. Neuron-targeted CAV1 expression enhances dendritic arborization and synaptic plasticity and protects against cognitive decline [11,17–19]. These observations position CAV1 as a critical modulator at the intersection of metabolic dysfunction and AD-related neuropathology. Upregulation of CAV1 may offer neuroprotection in certain contexts, and its interplay with APP may influence cellular vulnerability during disease progression [9,11]. Conversely, several studies reported that CAV1 is increased in the human brain in AD [13,20].

A gap in our understanding of AD includes the proteins and pathways in the diseased brain that depend on CAV1, whether these alterations in protein signaling are amyloid-dependent, and how faithfully they resemble changes in the human AD brain. Proteomics provides a powerful unbiased approach for the capturing of these complex molecular changes in AD mouse models, enabling high-resolution mapping of age- and genotype-dependent alterations across thousands of proteins within the hippocampus [21–24]. Studies have consistently found that early and progressive changes in the hippocampal proteome are closely linked to key pathological hallmarks of AD [22,24,25]. Large-scale analyses of human AD brain have converged on two dominant and reproducible axes, a coordinated loss of mitochondrial and synaptic proteins, and a gain of glial, immune and extracellular matrix proteins [26,27]. Interpreting causality and progression in human tissue is difficult due to inability to perform longitudinal examination and to end-stage pathology in most cases. Conversely, the translational significance of mouse data is strengthened profoundly if validated in the human disease dataset.

Thus, we sought to determine the mouse hippocampal proteome driven by familial Alzheimer’s disease (FAD)-linked mutant APP in an age-dependent manner [28]. Next, we asked how deletion of CAV1 will affect this proteome. Finally, we compared the protein signatures to the hippocampal proteome of human AD patients. For this purpose, hippocampal proteomes were quantitatively profiled in wild-type, APP knock-in (APPKI; *App^NL-G-F/NL-G-F^*), and APPKI_CAV1KO (*App^NL-G-F/NL-G-F^; Cav1^-/-^*) mice at 6 and 12 months of age to elucidate genotype-driven molecular pathways. We identified the set of proteins at which the mouse genotypes and human disease converge. Together, this comprehensive molecular approach advances understanding of APP and CAV1 interactions in neurodegeneration and identifies candidate pathways for intervention in AD and related disorders.

## 2 METHODS

### 2.1 Animals

All mouse experiments were approved by the University of Illinois at Chicago Institutional Animal Care and Use Committee. Males wild-type (WT), amyloid precursor protein knock-in (*App*^NL-G-F/NL-G-F^, APPKI), and APPKI_Caveolin-1 knockout (APPKI_CAV1KO) mice were used for this study. Mice were aged to either 6 months or 12 months, corresponding to early and later disease-associated time points, respectively. The onset of hippocampal Aβ deposition is at 4 months of age [28]. Animal protocols were approved by the University of Illinois at Chicago Institutional Animal Care and Use Committee. Mice used in this study were of C57Bl/6 background. APPKI mice were generated by Saito et al. [28]. *App*^NL-G-F/NL-G-F^ knock-in mice (APPKI) carry a humanised Aβ sequence together with the Swedish (NL), Arctic (G) and Beyreuther/Iberian (F) mutations at the endogenous *App* locus, and therefore overproduce aggregation-prone Aβ42 and develop progressive amyloidosis without the confounding effects of APP overexpression seen in transgenic models [28]. *App*^NL-G-F/NL-G-F^;*Cav1*^−/−^ mice (APPKI_CAV1KO) were generated by crossing the *App* knock-in line to the CAV1-null line, in which targeted disruption of *Cav1* abolishes caveolae and CAV1 protein without compromising viability [29]. Tail samples were obtained from mice at time of weaning to test for APPKI genotype. Animals were housed in standard housing conditions with up to five mice per cage on a 12h light–dark cycle and allowed to feed and drink ad libitum. Sample sizes for each group were 3 per genotype/age group.

### 2.2 Hippocampal isolation

Mice were deeply anaesthetized with isoflurane and transcardially perfused with ice-cold 1X PBS to clear intravascular blood. Brains were rapidly removed and placed on an ice-cold dissection surface. The two hemispheres were separated along the midline, the cortex was reflected laterally, and the hippocampus was dissected free of overlying cortex, fimbria and adherent white matter under a stereomicroscope. Isolated hippocampi were snap-frozen in liquid nitrogen and stored at −80 °C until processing.

### 2.3 Mouse hippocampal lysis and protein digestion

The mouse hippocampi were lysed, and proteins were digested as described previously [30]. Briefly, tissues were lysed in 5% sodium dodecyl sulphate (SDS) and 50mM triethylammonium bicarbonate (TEAB) supplemented with SIGMAFAST^TM^ protease inhibitor tablets (S8820, Sigma). A total of 100 µg of proteins was used for digestion using the S-trap Micro Spin Column (Protifi, Huntington, NY). The digested peptides were dried down for subsequent TMT isobaric labeling.

### 2.4 TMT labeling and LC-MS analysis

To create an unbiased pool for normalization across multiple TMT kits, an equal volume of lysates from one-year-old mouse hippocampal samples was combined and digested as described earlier [30]. The labeling of peptides from each sample was carried out in accordance with the manufacturer’s instructions. Following labeling, the samples were combined into a single microcentrifuge tube, dried in vacuo, and fractionated into 60 fractions using a high pH reversed-phase liquid chromatograph to reduce complexity. These fractions were concatenated into 20 fractions by combining three fractions for every 20, and once again dried in vacuo. Each fraction was resuspended in 0.1% v/v formic acid and injected into a Thermo NanoViper trap column (75 μm×20 mm, 3 μm C18, 100Å) (Thermo Fisher Scientific) installed on an Agilent 1260 Infinity nanoLC system (Agilent Technologies) and processed as described [31].

### 2.5 Human post-mortem hippocampal tissue

Studies involving human postmortem tissue were conducted with an approval from the institutional review boards (IRB) responsible for the respective cohorts. Tissues were obtained with appropriate informed consent. Fresh frozen human hippocampal tissue from donors with a neuropathological diagnosis of Alzheimer’s disease (AD, [n = 6) and from healthy agers (HA, [n = 6]) without significant neurodegenerative pathology were provided by the University of Washington Alzheimer’s Disease Research Center (ADRC) clinical core. Tissues were derived through a rapid tissue collection process, with a postmortem interval < 12 hours, followed by routine sampling and diagnostic neuropathological analysis according to NIA-AA guidelines for the pathological assessment of AD and related dementias [32], and the two groups were matched as closely as possible for age, sex and post-mortem interval.

### 2.6 Protein Digestion of human samples

Protein concentration of each sample was determined using Pierce™ BCA protein assay kit. For each sample, 50 microgram of protein was used for proteomics sample preparation. Proteins were digested and purified using the S-trap Micro Spin Column Digestion protocol (Protifi, Huntington, NY). Dried samples were resuspended in 5% sodium dodecyl sulfate (SDS), containing 50 mM triethylammonium bicarbonate (TEAB) and 1X SigmaFast protease inhibitor cocktail. Proteins were reduced and denatured with 20 mM final concentration of dithiothreitol (DDT) heated at 95 °C for 10 minutes, followed by alkylation with 40 mM of iodoacetamide in the dark at room temperature for 30 minutes. Samples were centrifuged at 14,000 xg for 10 min to remove any undissolved particles. Next, phosphoric acid was added to a final concentration of 1.2%. Samples were briefly vortexed to mix before 165 µL of S-trap binding buffer (90% MeOH, 100 mM TEAB) was added. Samples were vortexed again prior to loading onto the S-Trap Micro Spin Columns. After six washes with 150 µL of S-trap binding buffer with centrifugation at 1,000 xg, samples were digested with 2.5 microgram of trypsin in 50 mM TEAB buffer pH=8.0 overnight at 37 °C. Peptides were eluted by centrifugation at 4,000 xg using 40 µL of each of the following solutions: 50 mM TEAB, 0.2 % formic acid (FA), and 50% acetonitrile (ACN) 0.1% FA. After pooling the elution samples, the samples were dried in vacuo and resuspended in 0.1% formic acid for LC-MS/MS analysis.

### 2.7 Protein identification

Raw files from the LC-MS analysis were imported into Proteome Discoverer 2.3 (Thermo Fisher Scientific). These files were processed similarly as previously described [30]. In brief, the files were processed using the Sequest HT search engine and searched against the SwissProt *Mus musculus* and *Homo sapiens* database. Dynamic modifications considered during the analysis included oxidation (+15.995 Da; M), TMT6plex (+229.163 Da; S, T) (with modifications matching those of TMT10plex as per the manufacturer’s instruction), and acetylation (+42.011 Da; N-terminus). Static modifications included TMT6plex (+229.163 Da; any N-terminus) and carbamidomethylation (+57.021 Da, C). The quantification of identified proteins was carried out using the MSstatsTMT package, developed by Huang et al. in 2020 [33] within the R programming language. All samples were normalized to the unbiased pool sample.

### 2.8 Pathway analysis

Pathway analysis was performed using STRING (https://string-db.org/) [34] that comprises several tools for functional enrichment analysis. Significantly differentially expressed proteins (p-value < 0.05) were used for the functional enrichment analysis. The GO Cellular Component (GO CC) and GO Biological Processes (GO BP) were searched against *Mus musculus*. The significance threshold was set to 0.05 as a cutoff.

### 2.9 Differential abundance analysis

For each pairwise contrast, proteins were called differentially abundant at p < 0.05 and |log₂ fold change| ≥ 0.26 (a 1.2-fold change); both thresholds are drawn as dashed lines on every volcano plot. The mouse tables provide a median-normalized Log₂ fold change (Log_2_FC) and a two-sided p value per protein using SciPy in *Python*. Benjamini-Hochberg q-values were computed over all quantified proteins. Human data p values and adjusted p values are those exported by Proteome Discoverer [35]. The contrasts were WT 1-year versus 6-month; APPKI versus WT at each age; CAV1KO_APPKI versus APPKI at each age; and human AD versus healthy-agers (HA) hippocampus. Asterisks (*) in the protein x pathway heat maps mark proteins meeting these criteria in the contrast named by the column label.

### 2.10 Reactome pathway enrichment

Proteins were mapped to Reactome (release 97; [36]), a protein in a sub-pathway also belonging to every ancestor pathway. All quantified proteins of a contrast were ranked by log₂FC x −log₁₀ p and tested by pre-ranked gene set enrichment analysis [37] in GSEApy 1.3.1, using pathways with 5-500 quantified members, 10,000 permutations and random seed 2026. FDR is the normalized enrichment score (NES) based FDR of Subramanian et al. [37]. The KEGG ‘Alzheimer disease’ pathway was scored separately.

### 2.11 Gene Ontology over-representation analysis

The proteins upregulated (138) and downregulated (120) in aged WT hippocampus were registered as separate lists to STRING version 12.5 [34]. For Mus musculus, 137 and 119 genes were mapped by gene symbol. Gene Ontology Biological Process and Cellular Component terms were tested against STRING’s default whole-genome background. Up to 20 terms at FDR < 0.05 (Benjamini-Hochberg within category) are shown against STRING’s Signal score, with terms grouped at a similarity of 0.8 (grouping bar). Against the quantified proteome, which is generally preferred for proteomic data, no term reached FDR < 0.05.

### 2.12 Protein-protein interaction networks

Interactions were taken from STRING version 12.0 ([38]; Mus musculus) at a combined score ≥ 0.7 (high confidence). Nodes were the differentially abundant proteins in APPKI versus WT (439 proteins) and in CAV1KO_APPKI versus APPKI at 6 months (222 proteins). Nodes were grouped in circular bundles by top-level Reactome superfamily or by a single primary subcellular compartment from the COMPARTMENTS integrated channel; proteins without an assignment were grouped as ‘Not in Reactome’ or ‘Unassigned’. The number of edges was compared with 10,000 degree-matched random protein sets [39]. Networks were drawn with a custom Python layout (NetworkX; [40]).

### 2.13 Ageing and Alzheimer’s disease reference protein sets

Age-regulated proteins were intersected with GenAge (build 21), the Aging Atlas mouse gene sets [41] and CellAge [42]; human-derived sets were mapped to mouse by one-to-one NCBI Gene orthologs. An ‘AD protein’ was a member of any of three curated sets: Open Targets Platform [43] release 26.06, Alzheimer disease, genetic-association score ≥ 0.5 or overall association score ≥ 0.3 (human targets mapped to mouse by orthology); or KEGG pathway mmu05010 or hsa05010.

### 2.14 Cross-species comparison

Human compared to mouse log₂FC for the 2,053 proteins quantified in both mouse APPKI versus WT at 1 year and human AD versus HA, paired by upper-cased gene symbol. Of the 33 proteins passing the cut in both species, 26 changed in the same direction and 7 in opposite directions. All other cross-species analyses used one-to-one orthologs from NCBI Gene ([44]; 2,061 APPKI and 2,060 CAV1KO_APPKI pairs). Difference between the human and mouse log₂FC (Δ) was tested with z = Δ / √(SE² of human + SE² of mouse), the mouse SE back-calculated from the p value [45] and the human SE derived from the group coefficients of variation. An asterisk (*) in a Δ column marks p < 0.05 with |Δ| > 0.26, and a dagger (†) mark, in addition, a BH q < 0.05 over all ortholog pairs. Rows are human members of manually curated 16 pathways that pass the cut in at least two of human AD versus HA, APPKI versus WT and CAV1KO_APPKI versus APPKI at 1 year.

### 2.15 Targeted quantification of Aβ, APP and CAV1

Normalized abundance of Aβ peptides, APP metabolite peptides and CAV1 were compared across the three genotypes at each age by one-way ANOVA with Tukey’s correction in GraphPad Prism. Data are individual biological replicates (three animals per group) with the group median; ns, not significant; *p < 0.05, **p < 0.01, ***p < 0.001, ****p < 0.0001.

### 2.16 Tissue processing for immunoblotting

Frozen hippocampi were homogenized on ice in RIPA buffer supplemented with protease and phosphatase inhibitor cocktails (Thermo Fisher Scientific) using a motorized pestle and incubated on ice for a further 10 minutes. Homogenates were sonicated on ice at 20% power for three cycles of 15 seconds with 5-second rests between cycles, then centrifuged at 10,000 × g for 15 minutes at 4 °C to pellet insoluble debris. The supernatant was collected and protein concentration was determined with the BCA Protein Assay. Lysates were stored at −80 °C.

### 2.17 Human induced pluripotent stem cell lines

Two iPSC lines were used. The familial Alzheimer’s disease line HVRdi001-A-1 (APP717), carrying the *APP* V717I (London) mutation and derived from a 57-year-old male donor, was obtained from WiCell (https://www.wicell.org). The control line iPS28 (clone 3) is a karyotypically normal (46,XX) line derived from female dermal fibroblasts.

### 2.18 iPSC culture and expansion

Culture and differentiation followed the procedures described in [46]. Frozen vials from master stocks were thawed at 37°C and plated onto Matrigel hESC-Qualified Matrix-coated plates (Corning, 354277) in mTeSR Plus medium (STEMCELL Technologies, 100-0276) supplemented with 10 μM Y-27632 (ROCK inhibitor) for the first 24 hours post-thaw to enhance survival. Medium was refreshed daily. Individual colonies were mechanically dissected and passaged weekly. Unless otherwise noted, all reagents were purchased from STEMCELL Technologies.

### 2.19 Neural induction via embryoid body formation and neural progenitor cell derivation

Neural progenitor cells (NPCs) were generated from iPSCs using STEMdiff Neural Induction Medium containing SMAD pathway inhibitors, by an embryoid body (EB) formation approach. Confluent iPSCs were dissociated with Gentle Cell Dissociation Reagent and seeded at 3 × 10^6 cells per well into AggreWell 800 plates preconditioned with Anti-Adherence Rinsing Solution, giving approximately 10,000 cells per microwell. Medium was partially replaced daily for five days. EBs were then collected and plated onto poly-L-ornithine (Millipore Sigma, A-004-C)/laminin (Fisher Scientific, 23-017-015)-coated 6-well plates to induce neural rosette formation. After 7 days, neural rosettes were isolated with STEMdiff Neural Rosette Selection Reagent and replated on poly-L-ornithine/laminin-coated plates for NPC expansion. NPCs were either banked or used directly for differentiation and were expanded for no more than 4 passages.

### 2.20 Differentiation into forebrain neurons and collection for immunoblotting

For differentiation into neural precursors, NPCs were cultured for 7 days in STEMdiff Neural Progenitor Medium, dissociated with Accutase, and plated in STEMdiff Forebrain Neuron Differentiation Medium for a further 7 days. Neural precursors were then matured in the STEMdiff Forebrain Neuron Maturation Kit, with half-medium changes every other day. Neurons were harvested for immunoblotting 5 weeks after the onset of forebrain neuron differentiation. All culture steps were performed on tissue culture-treated plates.

For collection, culture medium was aspirated and cells were washed three times with ice-cold 1X PBS. Using accutase, the cells were harvested and centrifuged at 300 x g for 5 mins. The pellet was then incubated in RIPA buffer supplemented with protease and phosphatase inhibitor cocktails (Thermo Fisher Scientific) on ice for 10 minutes. Lysates were sonicated on ice at 20% power for three cycles of 15 seconds with 5-second rests, and centrifuged at 10,000 × g for 15 minutes at 4 °C. The supernatant was collected and protein concentration was determined with the BCA Protein Assay.

### 2.21 Western blotting

Equal amounts of protein (15μg per lane) were mixed with NuPAGE LDS Sample Buffer and NuPAGE Reducing Agent (Invitrogen) and denatured at 95 °C for 5 minutes. Samples were resolved on Bolt Bis-Tris Plus SDS-PAGE gels (Thermo Fisher Scientific) in Bolt MES SDS Running Buffer and transferred to nitrocellulose membranes using the iBlot 3 Dry Blotting System (Invitrogen). Membranes were blocked for 1 hour at room temperature in 5% non-fat dry milk in Tris-buffered saline with 0.1% Tween-20 (TBST), then incubated overnight at 4 °C with primary antibodies diluted in 5% milk: rabbit anti-caveolin-1 (Cell Signaling, 3267S, 1:1000) and mouse anti-actin (Thermo Fisher Scientific MA511869, 1:5000) as loading control. Membranes were washed three times for 15 minutes each in TBST, incubated with horseradish peroxidase-conjugated goat anti-rabbit (Promega, W4011, 1:5,000) or goat anti-mouse (Promega, W402B, 1:5,000) secondary antibody in 5% milk for 2 hours at room temperature, washed three times as before, and developed with SuperSignal West Pico PLUS Chemiluminescent Substrate (Thermo Fisher Scientific). Blots were imaged on an Azure Biosystems 300q Imaging System. Densitometric quantification of band intensities was performed in Fiji. Caveolin-1 signal was normalized to the loading control in the same lane, and values are expressed in arbitrary units (A.U.).

### 2.22 Statistics

Data are shown as mean ± SEM. Analyses were performed in Prism (GraphPad) using unpaired Student’s t-test comparisons in Figure S4, with n = 3 biological replicates per group. p values are denoted **p < 0.01, ***p < 0.001.

### 2.23 Software, data and code availability

Analyses used Python 3.13.15 with NumPy 2.5.3, pandas 3.0.6, SciPy 1.18.1, Matplotlib 3.11.2, NetworkX 3.7 and GSEApy 1.3.1 [47], all random seeds were 2026. All raw mass spectrometry data can be accessed on the MassIVE data repository (http://massive.ucsd.edu) with project ID MSV000103975 (ftp://MSV000103975@massive-ftp.ucsd.edu, username for web access: MSV000103975_reviewer, password: APP).

## 3 RESULTS

### 3.1 A hippocampal proteome reference for normal aging in the mouse

To characterize age-dependent changes in the hippocampal proteome and establish a reference for evaluating the effects of amyloid pathology and CAV1 deletion, we performed liquid chromatography-tandem mass spectrometry (LC–MS/MS) quantitative proteomics on hippocampal tissues collected from wild-type (WT), *App^NL-G-F/NL-G-F^* knock-in (APPKI), and APPKI mice lacking CAV1 (APPKI_CAV1KO) at 6 and 12 months of age (**Figure 1A**).

**Figure 1.**
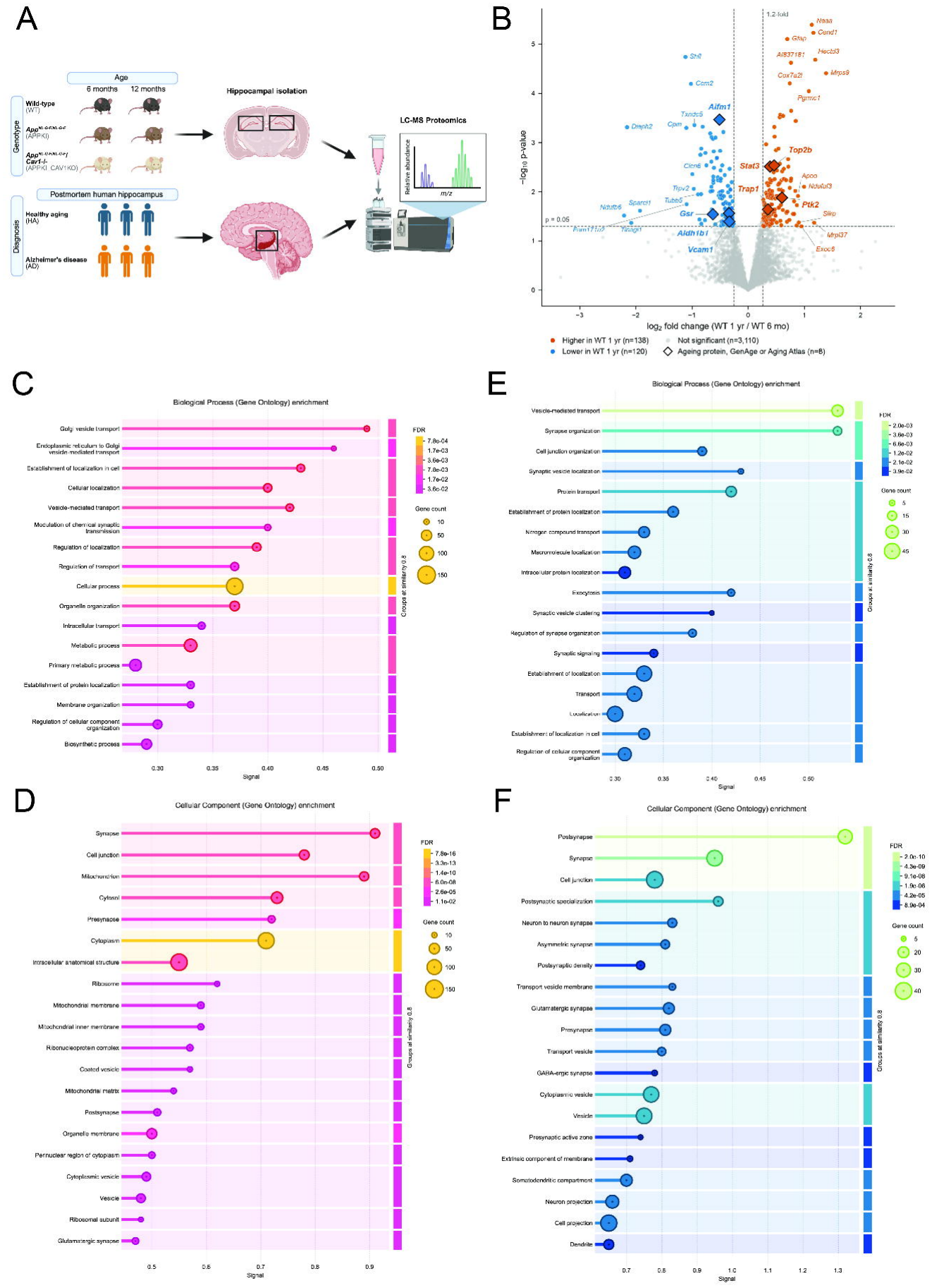
Age-dependent alterations in hippocampal proteome. **(A)** Experimental design. Hippocampus was isolated from wild-type (WT), *App*^NL-G-F/NL-G-F^ knock-in (APPKI) and *App*^NL-G-F/NL-G-F^;*Cav1*^−/−^ (APPKI_CAV1KO) mice at 6 and 12 months of age and from post-mortem human hippocampus of donors with Alzheimer’s disease (AD) and healthy ager donors (HA), and analyzed by liquid chromatography-tandem mass spectrometry. **(B)** Volcano plot of age-dependent alterations in protein expression in the WT hippocampus (1 yr versus 6 mo). Each point represents a differentially regulated protein; the *x*-axis is the log_2_ fold change and the *y*-axis the −log_10_ nominal *p*-value. Dashed lines mark *p* = 0.05 and a 1.2-fold change. Orange, higher in 1-year-old WT, blue-lower, and grey-not significant. Diamonds mark the eight proteins annotated as ageing-associated in GenAge or the Aging Atlas. The 15 most significant proteins in each direction are labelled. **(C, D)** Gene Ontology Biological Process enrichment **(C)** and Cellular Component **(D)** show upregulated pathways expressed in WT hippocampus with increased age. **(E, F)** Pathways that were downregulated in WT mice hippocampus with increased age. Lollipop length and position show the STRING “signal” score (enrichment strength combined with significance) and the color represents the false-discovery rate.

We first compared the profile of the hippocampal proteome of WT mice at 6 and 12 months of age. This comparison revealed 258 significantly altered proteins, of them, 138 were upregulated and 120 downregulated. This indicates a substantial proteomic remodeling during physiological aging (**Figure 1B**). Several differentially expressed proteins overlapped with established aging-associated proteins annotated in the GenAge and Aging Atlas databases [41,48]. The stress- and senescence-linked proteins TOP2B, STAT3, TRAP1 and PTK2 increased with age, whereas the apoptogenic flavoprotein AIFM1 and the antioxidant enzymes GSR and ALDH1B1 decreased. The proteins that increased with age predominantly play a role in the secretory and vesicular trafficking machineries and in mitochondrial and translational components.

Gene Ontology (GO) enrichment analysis revealed distinct functional signatures among pathways that were altered with age. Proteins exhibiting increased abundance were strongly enriched in biological processes associated with Golgi vesicle transport, endoplasmic reticulum-to-Golgi trafficking, intracellular localization, membrane organization, and cellular transport (**Figure 1C**). Cellular component enrichment further identified synaptic, mitochondrial, cytosolic, and ribosomal compartments, suggesting broad age-associated changes in intracellular trafficking, protein metabolism, and organelle organization (**Figure 1D**). Prominent individual increases included the astrocytic intermediate filament GFAP, consistent with the well-documented astroglia reactivity of the ageing hippocampus [49], together with several mitochondrial ribosomal and respiratory-chain assembly factors (MRPS9, MRPL37, NDUFAF3, COX7A2L, SLIRP) and the cell-cycle exit protein CEND1.

In contrast, the proteins decreasing with age were almost exclusively related to synapse structure and function. Enriched biological processes were synapse organization, synaptic vesicle localization and clustering, exocytosis and synaptic signaling (**Figure 1E**), and the enriched cellular components were postsynaptic specialization, density, neuron-to-neuron, asymmetric, glutamatergic and GABAergic synapse, presynaptic active zone and dendrite (**Figure 1F**). Together, these findings demonstrate that physiological hippocampal aging is characterized by increased representation of proteins associated with cellular trafficking and metabolic organization, accompanied by reduced abundance of proteins involved in synaptic maintenance and neuronal communication. The loss of synaptic protein content with age, in the absence of amyloid pathology, provides the baseline against which genotype effects must be interpreted, and is consistent with synapse density being the structural correlate most closely tied to cognitive performance in both ageing and AD [50].

### 3.2 Amyloid pathology induces progressive remodeling of the hippocampal proteome, characterized by altered neuronal signaling, cellular stress responses, and mitochondrial function

To investigate the effects of amyloid pathology on hippocampal protein composition, we next compared APPKI with WT hippocampus at each age. Mass spectrometry analysis confirmed the expected model behavior: Aβ-region peptide abundance was roughly doubled in APPKI relative to WT at 6 months and more than tripled at 1 year, whereas APP peptides outside the Aβ region did not differ between genotypes at either age **(Figure S1A, C, D, F)**. Aβ was represented by the tryptic peptide HDSGYEVHHQK (Aβ6–16), which carries the humanizing Y10 and H13 substitutions of the knock-in allele. APP outside the Aβ region was represented by the median of four ectodomain peptides common to all three genotypes, each sample being normalized to the pooled reference **(Figure S1G)**.

Reactome enrichment across the hierarchy revealed a coherent, age-dependent reorganization (**Figure 2A**). At both ages, neuronal pathway families were suppressed: transmission across chemical synapses and neuronal system were downregulated, with 6 pathways at 6 months of age and 10 downregulated pathways at 1 year. Conversely, programmed cell death and apoptosis pathways were upregulated at both 6 months to 1 year, while innate immune system and metabolism families, particularly metabolism of lipids and metabolism of carbohydrates, became progressively more enriched with age. Signaling superfamilies showed the opposite trajectory, with MAPK family signaling cascades and signaling by receptor tyrosine kinases enriched at 6 months (21 and 46 member pathways respectively) and downregulated by 1 year.

**Figure 2.**
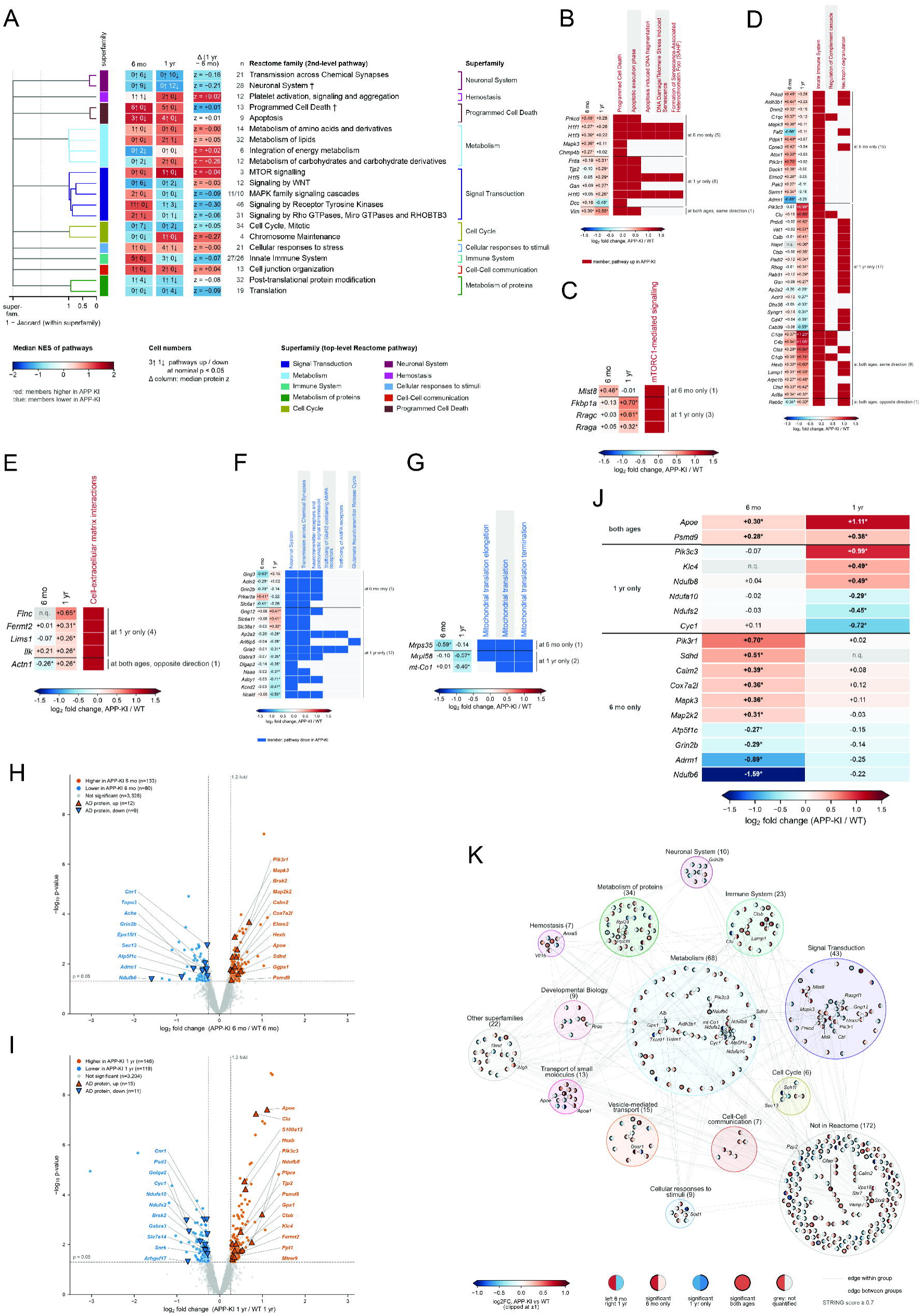
Amyloid pathology produces an age-dependent reorganization of the hippocampal proteome. **(A)** Reactome pathway enrichment of APPKI versus WT hippocampus at 6 months and 1 year, summarized at the second level of the Reactome pathway families and grouped by top-level superfamily. Left, dendrogram clustering families within each superfamily by 1 − Jaccard index of their member protein sets. Heat map cells show the median normalized enrichment score (NES) of the pathways of each family (red, members higher in APPKI and blue, lower). The numbers in each cell give the count of pathways reaching nominal *p* < 0.05 in the up (↑) and down (↓) direction. The Δ column shows the median protein-level *z*-score change between ages (1 yr/6 mo). *n*, number of quantified member proteins, where two values differed between ages. **(B-E)** Proteins underlying the upregulated cell-death and senescence pathways (**B**), the upregulated mTORC1-mediated signaling (**C**), upregulated Innate immune system, regulation of complement cascade and neutrophil degranulation pathways **(D)**, upregulated cell-extracellular matrix interactions **(E)**, the downregulated neuronal and synaptic transmission pathways (**F**), and the downregulated mitochondrial translation pathways **(G)**. Heat map cells show log_2_ fold change (APPKI/WT) at each age, \**p* < 0.05 significance. Red blocks represent the upregulated pathways. Rows are grouped by whether the protein was significant at 6 months only, at 1 year only, or at both ages. **(H, I)** Volcano plots of APPKI versus WT at 6 months **(H)** and 1 year **(I)**. Orange color denotes, higher expression in APPKI, blue- lower, and grey- not significant. Triangles mark members of the Alzheimer’s disease reference protein set, oriented by direction of change. **(J)** Log_2_ fold changes (APPKI/WT) at both ages for the proteins, grouped by whether they were significant at both ages, at 1 year only, or at 6 months only. Bold type with an asterisk indicates \**p* < 0.05; n.q., not quantified for that group. **(K)** High-confidence STRING network of all proteins significantly altered in APPKI hippocampus at either age, grouped by top-level Reactome superfamily. Node color indicates the log_2_ fold change, clipped at ±1, split nodes show 6 months (left) and 1 year (right), node outline indicates significance at 6 months only, at 1 year only, or at both ages.

Examination of the protein-level regulation shifts showed the upregulated death and senescence pathways were driven at 6 months by PRKCD, the linker histones H1F1 and H1F3, MAPK3 and CHMP4B, and at 1 year by a distinct set including FNTA, TJP2, H1F5, GSN and H1F0, with the intermediate filament VIM the only member increased at both ages (**Figure 2B**). mTORC1-mediated signaling was up-regulated, through MLST8 at 6 months and FKBP1A and the Rag GTPases RRAGA and RRAGC at 1 year (**Figure 2C**). Further analysis identified increased representation of proteins involved in innate immune signaling, complement regulation, neutrophil degranulation, and cell-extracellular matrix interactions (**Figures 2D, E)**. Specifically, at both ages, the classical complement components C1QA, C1QB, C4B together with CTSZ, CTSD, HEXB, LAMP1 and ARPC1B showed upregulation (**Figure 2D**). Coordinated accumulation of C1Q and C4 alongside lysosomal hydrolases is the proteomic signature of microglial complement-dependent synapse engulfment described in amyloid models [51] and parallels the microglial activation trajectory reported for this knock-in line [52], the simultaneous rise in CTSB, CTSD, CTSZ, HEXB and LAMP1 further indicates expansion of the autophagy-lysosome compartment, a consistent feature of amyloid pathology [53]. Second, cell-extracellular matrix interaction proteins rose specifically at 1 year (FLNC, FERMT2, LIMS1, ILK), while ACTN1 changed in opposite directions at the two ages (**Figure 2E**). These changes indicate that amyloid-dependent proteome alterations include inflammatory and extracellular processes in addition to neuronal and metabolic pathways.

Suppressed neuronal pathways proteins at 6 months include GNG3, ACTN2, GRIN2B and SLC6A1, while at 1 year a larger group of postsynaptic and neurotransmitter-handling proteins downregulated, among them are GRIA2, GABRA3, DLGAP2, AP2A2, KCND2 and NCALD (**Figure 2F**). Loss of the NMDA-receptor subunit GRIN2B at the earlier age and of the AMPA-receptor subunit GRIA2 at the 1-year-old age shows the deficit of the glutamatergic synapse at both ages. These alterations involved proteins contributing to synaptic organization, neurotransmission, and neuronal communication, indicating that amyloid pathology is accompanied by disruptions in pathways supporting hippocampal neuronal function. In addition, mitochondrial translation pathways were down-regulated, through MRPS35 at 6 months and MRPL58 and mt-CO1 at 1 year (**Figure 2G**). These proteomic changes suggest that amyloid-associated proteomic remodeling extends beyond synaptic processes to include regulators of cellular metabolism and mitochondrial protein synthesis.

Examination of the underlying altered proteins revealed that the 6-month signature was instead dominated by kinase-cascade components (PIK3R1, MAPK3, MAP2K2, BRSK2), calcium signaling (CALM2) and respiratory-chain subunits (COX7A2L, SDHD), with ACHE, GRIN2B, SEC13, ATP5F1C, ADRM1 and NDUFB6 reduced (**Figure 2H**). The 1-year signature was led by two of the strongest genetic risk factors for late-onset AD, APOE and CLU [54], together with the lysosomal hydrolases HEXB, CTSB and PPT1, the phosphoinositide 3-kinase PIK3C3 and the AD risk protein FERMT2 [55], while CNR1, PSD3, GOLGA2 and the respiratory-chain subunits CYC1, NDUFA10 and NDUFS2 were reduced (**Figure 2I**). A comparison of the two ages directly shows that only APOE and PSMD9 were significantly altered at both ages, and that APOE accumulation accelerated sharply with age (**Figure 2J**). Mitochondrial pathways appeared to undergo reconfiguration with age: NDUFB8 increased at 1 year while NDUFA10, NDUFS2 and CYC1 decreased, and the 6-month increases in SDHD and COX7A2L were not sustained (**Figure 2J**). Several proteins, including PIK3C3, KLC4, and mitochondrial NADH dehydrogenase subunits, were significantly altered only at 12 months, whereas PIK3R1, MAPK3, MAP2K2, and components of mitochondrial oxidative phosphorylation exhibited significant changes predominantly at 6 months. These findings suggest that amyloid pathology elicits both persistent and age-co-dependent molecular responses.

STRING interaction networks revealed interconnected clusters of differentially altered proteins that play a role in metabolism (68 proteins), signal transduction (43) and metabolism of proteins (34), with a comparatively small but densely connected neuronal system module (10) (**Figure 2K**). Grouping the same proteins by subcellular compartment shows multi organelle participation, including nucleus (91), plasma membrane (63), cytosol (62), mitochondrion (56) and endosome/lysosome (37) **(Figure S2A)**. Collectively, these findings demonstrate that amyloid pathology drives reorganization of the hippocampal proteome, including altered synaptic signaling, mitochondrial metabolism, cellular stress responses, and immune-associated processes. In addition, progressive pathology in concert with age lead to upregulation of amino acid-, carbohydrate- and energy-metabolism.

### 3.3 Caveolin-1 deletion reconfigures mitochondrial, extracellular matrix and stress-response proteins without altering Aβ load

Given the impact of amyloidosis and age on synaptic composition, neuronal signaling and neurotransmission, we sought to determine the contribution of CAV1 to amyloid-associated hippocampal proteomic alterations. For this, we compared the hippocampal proteome of APPKI_CAV1KO mice with age-matched APPKI controls at 6 and 12 months. Proteomics analysis validated that CAV1 levels were significantly diminished in the APPKI_CAV1KO hippocampus compared to APPKI, at both ages, along with its partner CAVIN1, consistent with cavin-1 being destabilized in the absence of caveolae [56] (**Figure 3B**). Interestingly, total Aβ peptide abundance in APPKI_CAV1KO did not differ from APPKI at either age **(Figure S1A, D)**, and APP outside the Aβ region was unchanged **(Figure S1B, C, E, F)**.

**Figure 3.**
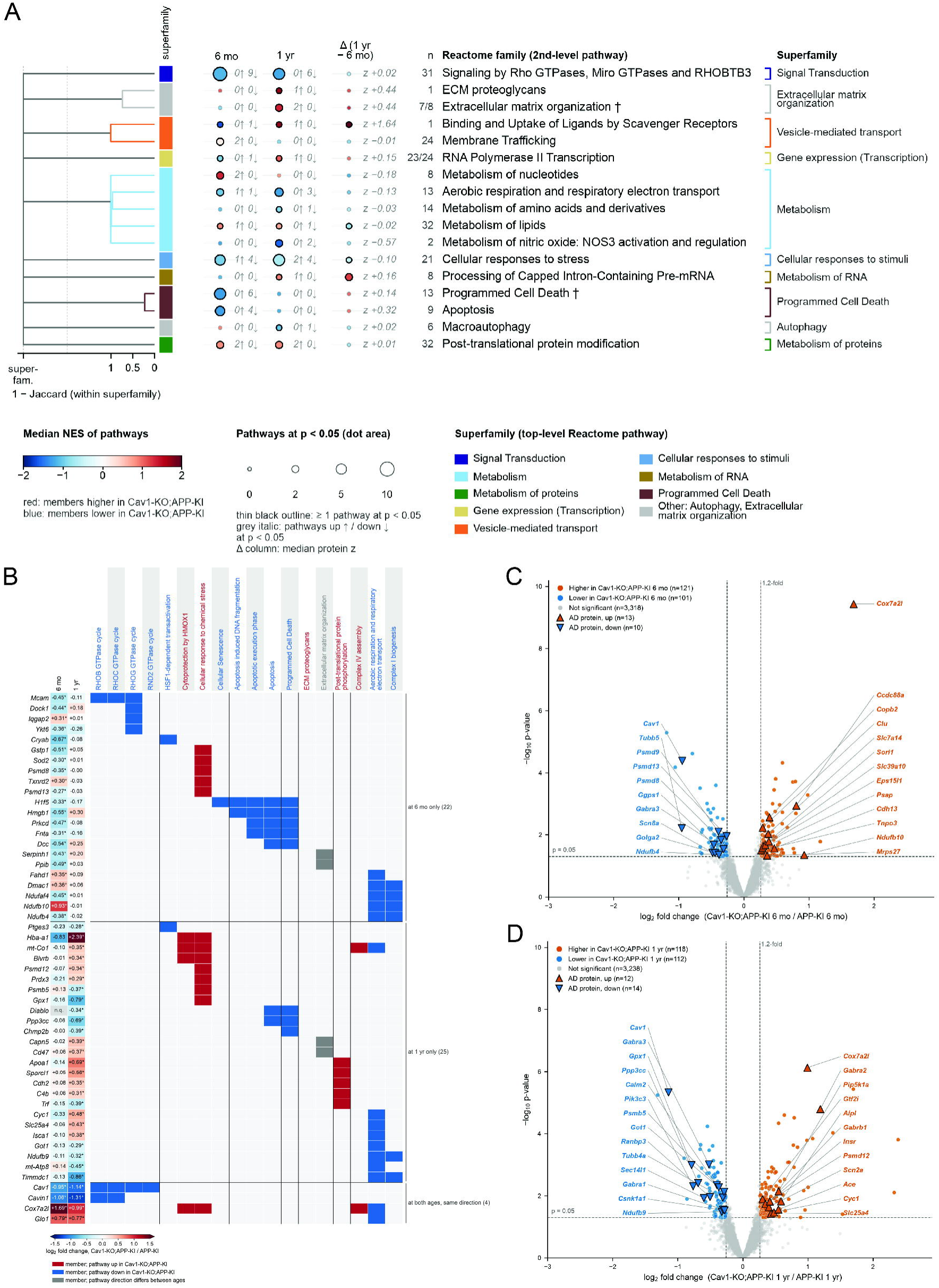
Caveolin-1 deletion remodels mitochondrial, extracellular matrix and stress-response proteins on the APPKI background. **(A)** Reactome pathway enrichment for APPKI_CAV1KO versus APPKI hippocampus at 6 months and 1 year, enrichment is encoded by dot color (median normalized enrichment score (NES); red, indicates pathways higher in APPKI_CAV1KO; blue- lower) and dot area (number of pathways at * *p* < 0.05). A thin black outline marks families with at least one pathway at *p* < 0.05. The grey italic numbers display counts of up- and down-regulated pathways. The Δ column shows the median protein-level *z*-score change between ages (1 yr/6 mo). ^†^Families whose quantification differed between ages. **(B)** Proteins driving the enriched pathway families. Heat map cells give log_2_ fold change (APPKI_CAV1KO/APPKI) at each age, with asterisks shows * *p* < 0.05. The blocks in the right-hand matrix indicate pathways and are colored red where the pathway is upregulated in APPKI_CAV1KO, blue where downregulated, and grey where the direction differs between the two ages. Rows are grouped as significant at 6 months only, at 1 year only, or at both ages in the same direction. **(C, D)** Volcano plots of APPKI_CAV1KO versus APPKI at 6 months **(C)** and 1 year **(D)**. Orange color indicates proteins higher in APPKI_CAV1KO, blue-lower; grey-not significant. The triangles display the Alzheimer’s disease related protein set, oriented by direction of change. CAV1 is among the most significantly reduced proteins at both ages, confirming the deletion.

Reactome pathway enrichment analysis identified that CAV1 drives alterations in pathways related to mitochondrial metabolism, intracellular signaling, extracellular matrix organization, cellular stress responses, and programmed cell death (**Figure 3A**). Among the pathways showing reduced protein expression in APPKI_CAV1KO mice were signaling by Rho-family GTPases, particularly Rho GTPase- and RHOBTB3-associated signaling, in agreement with caveolin-1 acting upstream of Src- and Rho-dependent signaling [57]. Similarly, the pathways involved in cellular responses to stress, programmed cell death are also downregulated, whereas extracellular matrix organization and ECM proteoglycans, became enriched at 1 year. These alterations were particularly evident at 6 months, suggesting that the loss of CAV1 affects cytoskeletal regulatory and stress-associated signaling pathways in the development of amyloid pathology. Furthermore, several proteins associated with vesicle-mediated trafficking, membrane transport, and intracellular signaling were differentially enriched following CAV1 deletion. These findings are consistent with the involvement of CAV1 in membrane-associated signaling and suggest that its loss is accompanied by changes extending beyond intracellular metabolic pathways to membrane-associated and extracellular processes. Notably, NOS3 activation and regulation was suppressed at 1 year, the expected consequence of deleting the caveolin scaffolding domain that inhibits endothelial nitric oxide synthase [58] (**Figure 3A**).

At 6 months of age, CAV1 deletion induced upregulation of redox and proteasome signaling. Specifically, the antioxidant enzymes GSTP1, SOD2 and TXNRD2 that play a role in redox pathways, the small heat-shock protein CRYAB, the proteasome subunits PSMD8 and PSMD13, and HMGB1 were upregulated. At 1-year of age, CAV1 deletion evoked upregulation of iron handling and to mitochondrial respiration: HBA-A1, mt-CO1, BLVRB, PRDX3 and GPX1, together with TIMMDC1, mt-ATP8, NDUFB9, SLC25A4 and CYC1 (**Figure 3B**). Beyond CAV1 and CAVIN1, only two proteins changed consistently at both ages: the respiratory supercomplex assembly factor COX7A2L and the glyoxalase GLO1, both play a role in metabolic pathways (**Figure 3B**). A coordinated mitochondrial phenotype is an expected outcome of CAV1 loss, which causes cholesterol-dependent mitochondrial dysfunction, increased apoptotic susceptibility in non-neural cells [59] and compromises mitochondrial morphology in neurons [19]. The suppression of respiratory electron transport reported here is also the pathway most robustly decreased in human AD brain proteomes [26,27] and a deficit now shown to originate in part in glia [60].

Examination of differentially expressed proteins at each time point revealed downregulation in proteasome subunits PSMD9, PSMD13 and PSMD8 and the GABA_A_ receptor subunit GABRA3, while CLU, SORL1, PSAP, COPB2, EPS15L1, CDH13 and COX7A2L increased at 6 months of age (**Figures 3C**). At 1 year, there appeared to be GABAergic restructuring, with increased GABRA2 and GABRB1 and decreased GABRA1 and GABRA3. Interestingly, deletion of CAV1 resulted in upregulation of INSR. Insulin receptor signaling is impaired in the brains of the AD-risk T2DM and in AD [10]. Indeed, high-confidence STRING network analysis, grouped by Reactome superfamily and by subcellular compartment revealed that proteins altered by CAV1 deletion formed interconnected functional clusters associated with cellular metabolism, stress signaling, extracellular matrix organization, and mitochondrial compartments **(Figure S3)**.

With Aβ abundance unchanged at both ages, these differences place CAV1 upstream of the hippocampal response to amyloid rather than of amyloid accumulation itself. CAV1 loss advances the metabolic, vascular and inhibitory remodeling that accompanies progressive amyloidosis.

### 3.4 Convergence of mouse genotypes with the human Alzheimer’s disease hippocampal proteome

In parallel, post-mortem hippocampal tissues from individuals with Alzheimer’s disease (AD) and healthy agers (HA), who perform in cognitive test in an age-appropriate manner, were analyzed to identify conserved proteomic alterations associated with the human disease, as well as with CAV1 role in the brain.

A comparison of the human AD and HA hippocampal proteome revealed 2,483 differentially expressed proteins. Of them, 185 were upregulated in AD and 116 downregulated (**Figure 4A**). Proteins that play a role in extracellular matrix and cytoskeleton were upregulated. For example, the collagens COL6A2, COL6A3 and COL14A1, the proteoglycans BGN and PRELP, FLNA, ACTA2, ANXA1 and ANXA2, and immunoglobulins (IGHG1, IGKC). In contrast, proteins that play a role in mitochondrial function were downregulated, including subunits of complex I (NDUFC2, NDUFB4, NDUFB6), complex III (UQCR10), complex IV (COX6C, COX7A2, COX6B1) and the F_1_F_o_-ATP synthase (ATP5PB). In addition, proteins that play a role in synaptic plasticity, such as the glutamate receptor subunit GRIA1 and the sodium/calcium exchanger SLC24A2, were also downregulated. The upregulation of extracellular matrix and immune response with concomitant loss of oxidative phosphorylation machinery and synaptic plasticity were observed in both the human and mouse analyses. These results are in agreement with published large-scale human AD brain proteomes [26,27]. In contrast, CAV1 was significantly increased in AD hippocampus (**Figure 4A**), while not changing in the mouse hippocampus, suggesting a species-specific effect of CAV1 regulation.

**Figure 4.**
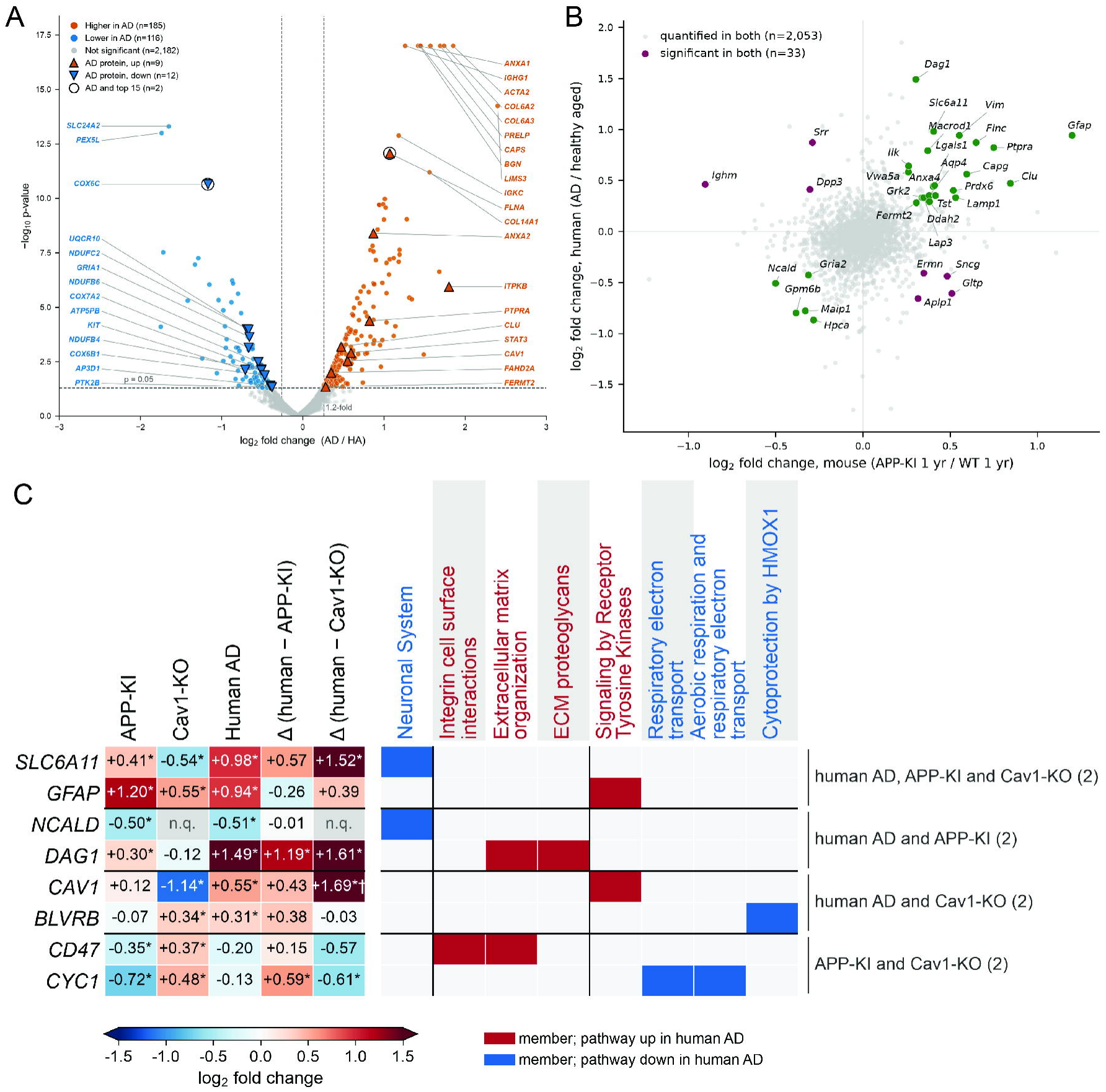
The human AD hippocampal proteome converges with the mouse genotypes on a shared set of proteins. **(A)** Volcano plot of human hippocampus, AD versus healthy agers (HA). Orange, higher in AD, blue-lower and grey, not significant. Triangles mark the Alzheimer’s disease protein set, oriented by direction of change. The circled symbols mark the two proteins that are both in AD and among the 15 most significant proteins overall. **(B)** Cross-species comparison of log_2_ fold changes for the 2,053 proteins quantified in both the mouse APPKI 1 yr versus WT 1 yr contrast (*x*-axis) and the human AD versus HA contrast (*y*-axis). Grey dots, quantified in both species but not significant in any. The colored dots are significant in both species where green where the direction of change agrees between species, dark red is discordant. **(C)** The eight proteins shared between human AD and at least one mouse genotype. Left, log_2_ fold changes for APPKI (APPKI versus WT, 1 yr), CAV1-KO (APPKI_CAV1KO versus APPKI, 1 yr) and human AD (AD versus HA), together with the differences Δ(human/APPKI) and Δ(human/CAV1-KO). \**p* < 0.05 and n.q. indicates not quantified. Right, the Reactome pathways named in the column headers, colored red where the pathway is up-regulated in human AD and blue where it is down-regulated. Rows are grouped by which comparisons each protein is shared between, as indicated at the right.

Direct comparison of the mouse APPKI 1-year signature with the human AD signature (**Figure 4B**) identified 2,053 proteins that were altered in both species. Of these, 33 proteins were significantly altered in both, with twenty-six of them altered in the same tendency. Several of these proteins were related to astrocyte homeostasis and function, including, GFAP, VIM, AQP4, SLC6A11, LGALS1 and CLU (**Figure 4B**). All these increased in both species. This agrees with a previously described phenotype of reactive astrogliosis, altered perivascular water handling and astrocytic GABA transport [61]. Two members of this set are CAV1-dependent: perivascular AQP4 [62], and CLU, a secreted chaperone that binds Aβ and is encoded at an AD risk locus [54]. GFAP in particular is now an established fluid biomarker of amyloid-associated astrocytic reactivity [63]. The concordant set also included the matrix and adhesion proteins DAG1, FLNC, ILK and FERMT2, the phosphatase PTPRA [64], the redox enzyme PRDX6, the lysosomal membrane protein LAMP1 and the kinase GRK2, while the neuronal calcium sensors NCALD and HPCA, the AMPA receptor subunit GRIA2 and the glycoprotein GPM6B decreased in both (**Figure 4B**). Seven proteins that were altered showed opposite tendency, including IGHM, SRR, DPP3, APLP1, SNCG, GLTP and ERMN, which plausibly reflect species differences in immune and myelin composition rather than shared disease biology.

Finally, we asked which proteins are shared between the human disease and each mouse genotype. We observed that SLC6A11 and GFAP were significantly altered in human AD, APPKI and APPKI_CAV1KO, identifying astrocytic GABA transport and astrogliosis as the one axis common to amyloid accumulation, caveolin-1 loss and human disease. Interestingly, we observed that both GFAP and SLC6A11 were upregulated in the human hippocampal proteome compared to the APPKI_CAV1KO proteome, suggesting that loss of CAV1 exacerbates the pathological upregulation of these proteins (**Figure 4C**). NCALD and DAG1 showed the same tendency in the APPKI mice and the human disease. Interestingly, similarly to GFAP and SLC6A11, their expression was upregulated in the human AD compared to APPKI_CAV1KO hippocampi, suggesting that the absence of CAV1 may facilitate their upregulation in the human disease (**Figure 4C**). Both CAV1 and BLVRB were mildly upregulated in the human disease. For CAV1 this is the expected mirror-image relationship, increased in human AD and decreased on *Cav1* deletion, and the Δ(human/CAV1KO) of +1.69 is the largest effect in the panel. CD47 and CYC1 were downregulated in the APPKI and in the human disease. CYC1 was upregulated with CAV1 loss, similarly to CD47 (**Figure 4C**). These two proteins therefore mark points at which amyloid and caveolin-1 exert opposing regulatory mechanisms over respiratory electron transport and integrin cell-surface interactions pathways that are themselves down- and up-regulated in human AD respectively. The Reactome membership analysis of these proteins underscores that the mitochondrial axis is suppressed in mouse and human AD and following CAV1KO (respiratory electron transport, aerobic respiration, cytoprotection by HMOX1). In addition, the matrix-receptor axis was elevated in these conditions (integrin cell-surface interactions, extracellular matrix organization, ECM proteoglycans, signaling by receptor tyrosine kinases).

Taken together, the data show that amyloid pathology and caveolin-1 loss produce some overlapping hippocampal proteome signatures that converge on mitochondrial respiration, extracellular matrix organization and GABAergic synaptic composition independently of Aβ load. Hence, amyloid accumulates progressively from processing of an unchanged amyloid precursor pool, suggesting caveolin-1 does not govern how much of it accumulates.

## 4 DISCUSSION

The present proteomic study identifies age-dependent hippocampal proteomic alterations in the amyloidogenic brain, and whether there are any similarities observed in the human Alzheimer’s disease. First, we showed that levels of CAV1 are different in mouse and human models of AD, which may explain the discrepancy in the literature **(Figure S4)**. This may suggest that there is a species-specific mechanism that differentially regulates CAV1 levels.

Age-dependent alterations in proteome in wild-type hippocampus included reduced abundance of synaptic proteins concomitantly with upregulation of vesicular trafficking, mitochondrial and ribosomal proteins and GFAP. While similar tendencies were also observed in the diseased AD profile, these results suggest that the misregulation of these mechanisms precedes the onset of AD and underlie the increased vulnerability of the aging brain to AD. Of particular note is the downregulation of synaptic pathways, thought to be an early stage of AD. Here we show that these alterations precede AD development. These pathways could provide therapeutic preventative targets.

APPKI hippocampi showed substantial proteomic alterations at both 6 months and 1 year, indicating that APP-driven molecular remodeling begins early and progresses with age. In continuation of the aging-dependent process observed in the wild type mice, transmission and synaptic pathways, as well as mitochondrial, were downregulated at both ages in the APPKI mice, while apoptotic pathways were upregulated. Notably, the machinery for synapse removal was upregulated while synaptic content downregulated. The synaptic pathway changes are particularly important because synaptic dysfunction is one of the strongest correlates of cognitive decline in AD. Proteomic analysis of the dentate terminal zone of the perforant path in human AD supports impaired presynaptic signaling as a feature of vulnerable hippocampal circuitry [65]. Pulse-chase proteomics in APP knock-in mouse models similarly showed that early Aβ proteotoxicity selectively impairs turnover of presynaptic terminal proteins, including synaptic vesicle-associated proteins, identifying the presynaptic compartment as a vulnerable site in early AD pathogenesis [66]. The suppression of mitochondrial translational pathways concomitantly with the upregulated mTORC1 signaling suggests compromised capacity of synaptic maintenance. This data is consistent with mitochondrial failure being a proximate rather than terminal event in AD [67].

Immune pathways and metabolism of lipids and carbohydrates became progressively more enriched with age. At 6 months, post onset of plaque deposition, the response is dominated by neuronal homeostasis signaling pathways, including kinase cascades, together with calcium signaling and cell-death pathways. As amyloidosis progresses and is accompanied by gliosis by 12 months, the dominating altered proteins are APOE, clusterin. APOE and CLU are the two strongest genetic risk factors of late-onset AD. Altered expression was further led by lysosomal hydrolases and complement components. The complement and lysosomal components are mechanistically linked. Coordinated accumulation of C1q and C4 together with expanded lysosomal capacity is the proteomic correlate of complement-dependent microglial engulfment of synapses, thought to be a prerequisite for synapse loss in amyloid models [51] and follows the microglial activation trajectory described in the APPKI mice [52]. The parallel rise in cathepsins and LAMP1 indicates expansion of the autophagy-lysosome system, a consistent and early feature of amyloid pathology [53]. Human neuronal models further show that *APP* gene dosage and APP processing can disrupt lysosome-autophagy function, while normalizing *APP* can rescue endolysosomal dysfunction in *APP* duplication and trisomy 21-derived neurons [68].

Interestingly, in contrast to our previous observations using Western blot analysis of protein lysate of human and mouse type-2-diabetes brain [8] and cultured human cells, CAV1 deletion showed no change in the Aβ and APP abundance by Mass spectrometry **(Figure S1)**. An important caveat to this observation is that the quantification as done by mass spectrometry, was unable to distinguish between the different species of Aβ due to tryptic digestion. Thus, based on this, it would be difficult to assess whether CAV1 deletion alters the ratio and or abundance of more aggregation-prone forms of this peptide. Likewise, it is difficult to discriminate between full length APP and its metabolites using the conditions used in this study, thus, does not enable the quantification of APP processing. Another possibility is that CAV1 operates downstream of or parallel to Aβ production.

A comparison between the proteome of APPKI_CAV1KO and APPKI showed that CAV1 deletion exacerbated the alterations of pathways observed in aging in wild type and in amyloid progression in APPKI. That included the upregulation of ECM organization and proteoglycan pathways and the downregulation of synaptic transmission, membrane trafficking, response to stress, as well as mitochondrial pathways. Notably, CAV1 deletion led to the upregulation of SORL1 implicated in AD [69]. This sorting receptor localized to endosomes, contains LDL receptor-like domain. In contrast, some pathways showed opposite tendencies than observed in the APPKI, for example, metabolism of carbohydrates and lipids that were upregulated in APPKI while downregulated in the absence of CAV1. Some alterations were aligned with known CAV1 function. For example, suppression of Rho GTPase signaling is the expected consequence of losing a scaffold that organizes Src- and Rho-dependent membrane signaling [57]. In summary, we observed pathways were APP and CAV1 converge and have a synergistic effect, pathways where CAV1 overrides APP effect, and some pathways were CAV1 seems to operate independently of APP.

CAV1 was significantly increased in human AD hippocampus (**Figure 4A**), as shown by the earlier report of elevated CAV1 in AD cortex [13]. A caveat here is that this observation represents total CAV1 in the AD brain. Future experiments should attempt to examine levels in parenchyma versus microvessels [10]. Elevated CAV1 may be a compensatory mechanism that limits the same processes its removal exacerbates and may explain a putative protective effect to the overexpression of neuronal CAV1 [11,17,18] while its deficiency being sufficient for the facilitation of AD-like pathology in a metabolic model [8]. Alternatively, elevation may be part of the pathology, for example a vascular or astrocytic reaction, since CAV1 increases with cellular senescence and oxidative stress [70]. Future experiments should examine this in a cell-specific manner.

The profile of APPKI and APPKI_CAV1KO converge with human AD on coherent set of proteins centered on reactive astrocytes and on matrix-adhesion signaling, and they exert opposing effect over two of them. The overlap between APPKI mouse pathways and human AD-associated signatures suggests that the APPKI hippocampal proteome captures disease-relevant molecular features. Importantly, SLC6A11 and GFAP are the only two proteins altered in human AD, APPKI and CAV1KO, in the same direction, which identifies astrocytic GABA transport and astrogliosis as the one axis common to amyloid accumulation, CAV1 loss and the human disease. GFAP is well established fluid biomarker of amyloid-associated astrocytic reactivity [63] makes this axis the most immediately translatable element of the dataset. The second concordant group, DAG1, FLNC, ILK, FERMT2, PTPRA, belongs to integrin-linked adhesion and matrix coupling pathways. FERMT2 is an established AD risk gene that acts on APP metabolism and on tau-dependent toxicity [55], and PTPRA regulates integrin and Src signaling at the membrane [64]. Coordinated change in this module in both species, together with the collagen and proteoglycan increases (COL6A2, COL6A3, COL14A1, BGN, PRELP) that dominate the human signature, suggesting that matrix-receptor coupling is not a late bystander phenomenon. It also provides a plausible point of contact between CAV1 biology and genetic AD risk, since caveolae are mechanosensitive structures, whose assembly responds to membrane tension [71]. It should be noted that the pathway enrichment analysis from our work is hypothesis-driven and does not prove functional activation or inhibition of the predicted pathways. Therefore, future work should validate alterations observed here, using functional assays.

In summary, this study identifies age-dependent hippocampal proteomic remodeling in APPKI mice and demonstrates that CAV1 loss modifies key APP-associated pathways. These findings position CAV1 regulated membrane and synaptic pathways as potential modifiers of APP-associated hippocampal vulnerability and provide a framework for future functional validation of CAV1 sensitive targets in AD-related neurodegeneration.

## CONCLUSION

Amyloid accumulation and CAV1 loss remodel the mouse hippocampal proteome. Amyloid drives an age-dependent progression protein alterations that span a wide range of pathways. Some of these pathways intersect with human AD hippocampus, specifically astrocytes reactivity and matrix-adhesion coupling. Together with the elevation of CAV1 in human AD hippocampus, the data identifies that CAV1 regulates pathways in an amyloid-dependent and -independent manner.

## CONSENT STATEMENT

All human subjects provided informed consent.

## Supplementary figure legends

**Figure S1. Aβ, APP and caveolin-1 expression in the three mouse genotypes.** Normalized protein abundances from the hippocampal proteomes of WT, APPKI and APPKI_CAV1KO mice at 6 months **(A-C)** and 1 year **(D-F)**. **(A, D)** Expression of peptides mapping to the Aβ region of APP, expressed as normalized abundance (%). **(B, E)** Expression of CAV1. **(C, F)** Expression of APP peptides excluding the Aβ region, expressed as normalized abundance (%), showing that the knock-in allele does not change total APP expression. Each point is one biological replicate (**[n = 3]** per group) and the horizontal line is the group median. One-way ANOVA with Tukey’s multiple-comparison test; ns, not significant; *p *< 0.05,* **p *< 0.01,* ***p *< 0.001,* ****p < 0.0001. **(G)** APP sequence of the App knock-in allele. Red box, the Aβ-region peptide used to quantify Aβ, the three humanizing substitutions within Aβ (G5R, F10Y, R13H) that distinguish knock-in from wild-type mouse Aβ. Blue boxes, the four ectodomain peptides used to quantify APP outside Aβ, whose sequences are identical in all three genotypes; magenta residues, the Swedish (KM670/671NL), Arctic (E22G) and Iberian (I716F) mutations. Because HDSGYEVHHQK is generated by tryptic digestion, it reports the summed abundance of all APP-derived species containing Aβ6–16 and cannot be assigned to a particular Aβ isoform. The analysis therefore constrains total Aβ abundance only.

**Figure S2. Amyloid pathology remodels the hippocampal proteome across every subcellular compartment. (A)** High-confidence STRING network of all proteins significantly altered in APPKI hippocampus at either age, grouped here by primary subcellular compartment rather than by Reactome superfamily. Node colour gives the log_2_ fold change clipped at ±1, split nodes show 6 months (left) and 1 year (right), node outline indicates significance at 6 months only, 1 year only or both ages, and grey nodes were not quantified. Dark edges connect proteins within a compartment, light edges between compartments.

**Figure S3. Caveolin-1-driven pathways and their cellular distribution.** High-confidence STRING networks of the proteins significantly altered in APPKI_CAV1KO versus APPKI hippocampus at 6 months * *p* < 0.05, grouped by top-level Reactome superfamily **(A)** and by primary subcellular compartment **(B)**. Node color gives the 6-month log_2_ fold change (APPKI_CAV1KO/APPKI) clipped at ±1. Dark edges connect proteins within a group and are colored by that group; light grey edges connect proteins in different groups.

**Figure S4. Caveolin-1 is reduced in APPKI mouse hippocampus but elevated in APP-mutant human iPSC-derived neurons. (A)** Representative immunoblots of Cav-1 (∼23 kDa) and actin (loading control) in hippocampal lysates from WT and APPKI mice at 1 year of age (n = 3 per genotype). **(B)** Densitometric quantification of **A**, expressed as Cav-1 normalized to actin. **(C)** Representative immunoblots of Cav-1 and actin in 5-week-old neurons differentiated from control and APP717 human iPSCs (n = 3). **(D)** Densitometric quantification of **C**. Student’s *t-test*, **p *< 0.01,* ***p *< 0.001*.

