## Supplementary figures and images for "Amyloid and caveolin-1 remodel the aging hippocampal proteome in Alzheimer’s disease"

### Supplemental figure 1

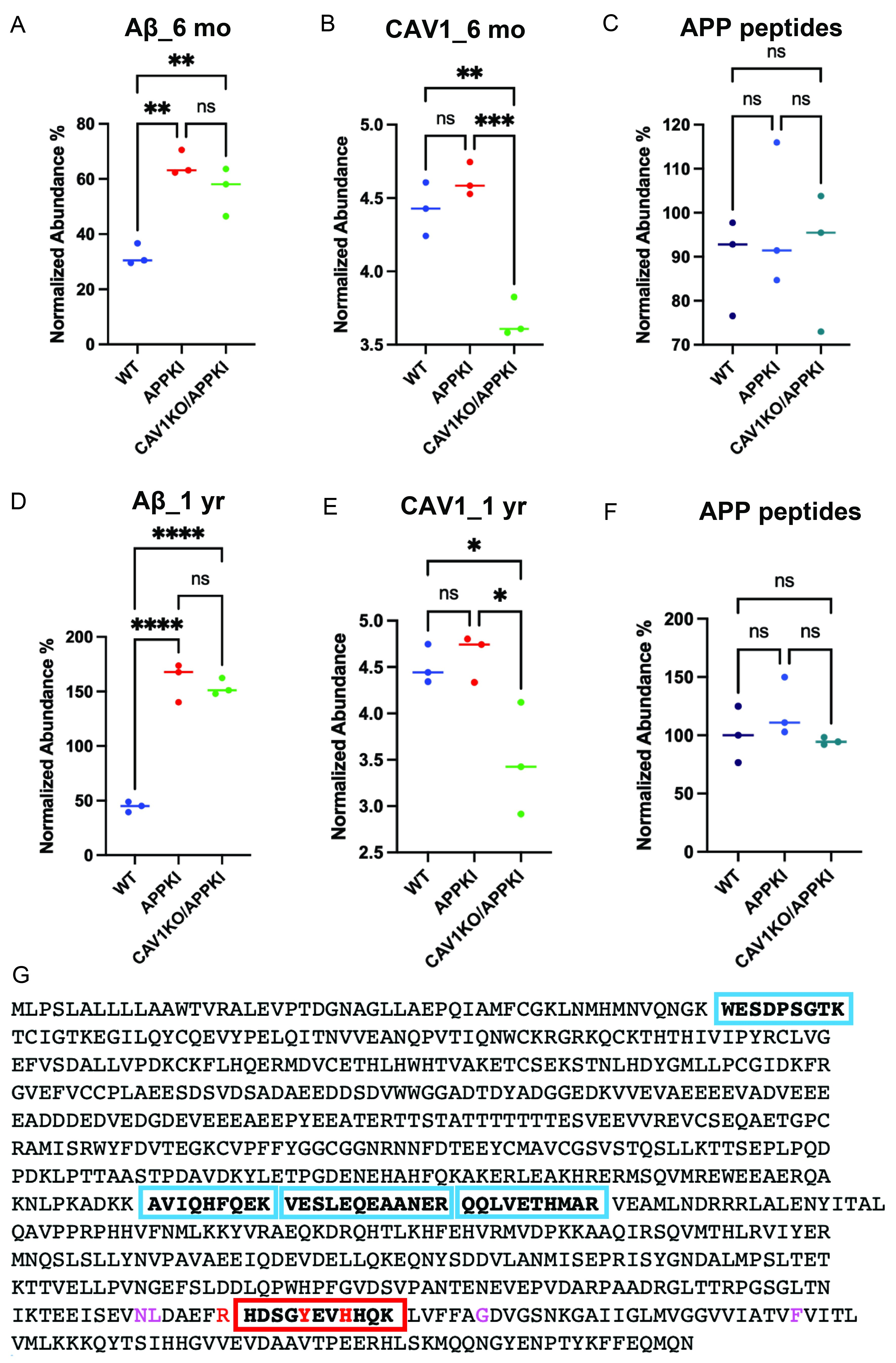

### Supplemental figure 2

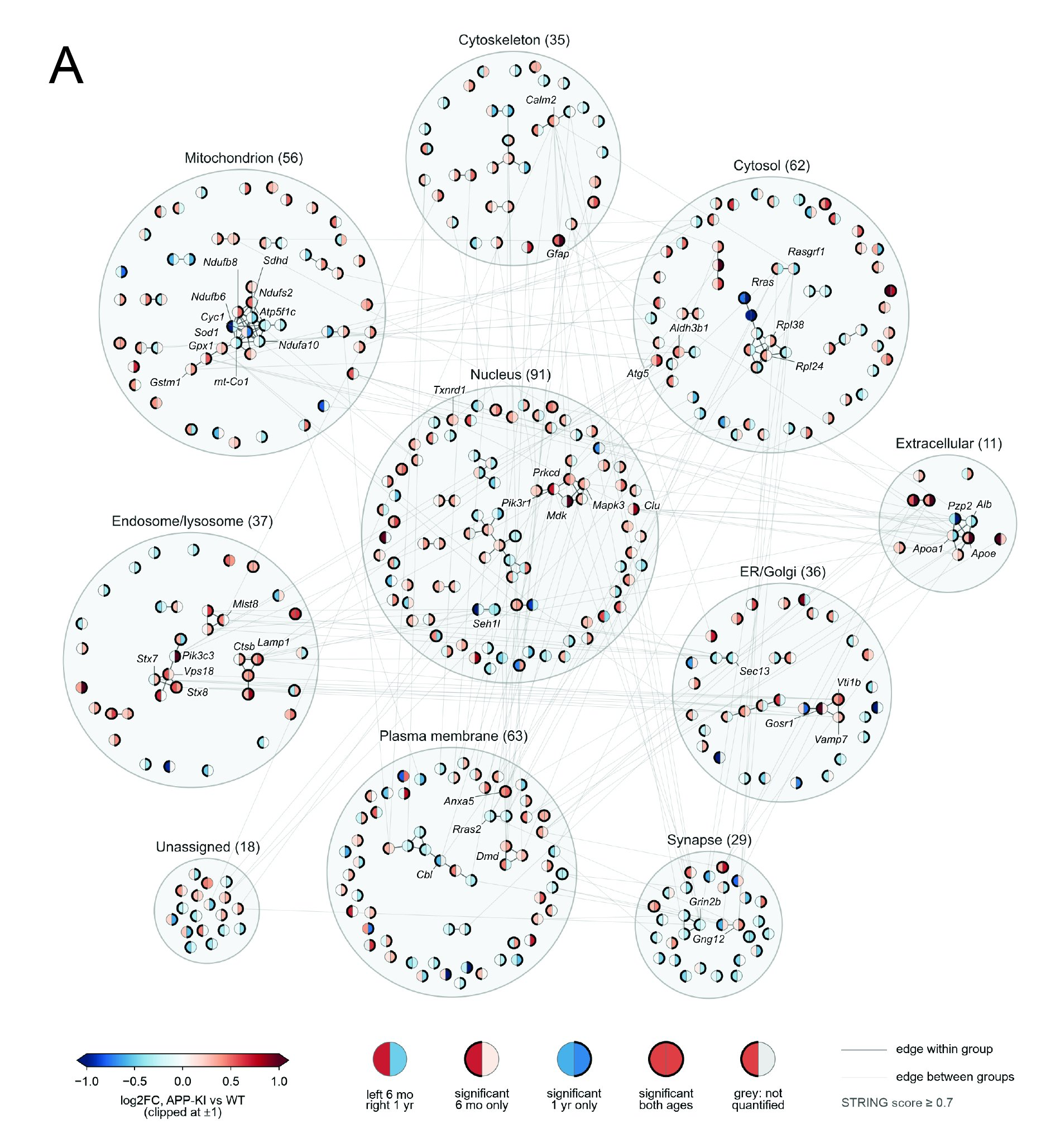

### Supplemental figure 3

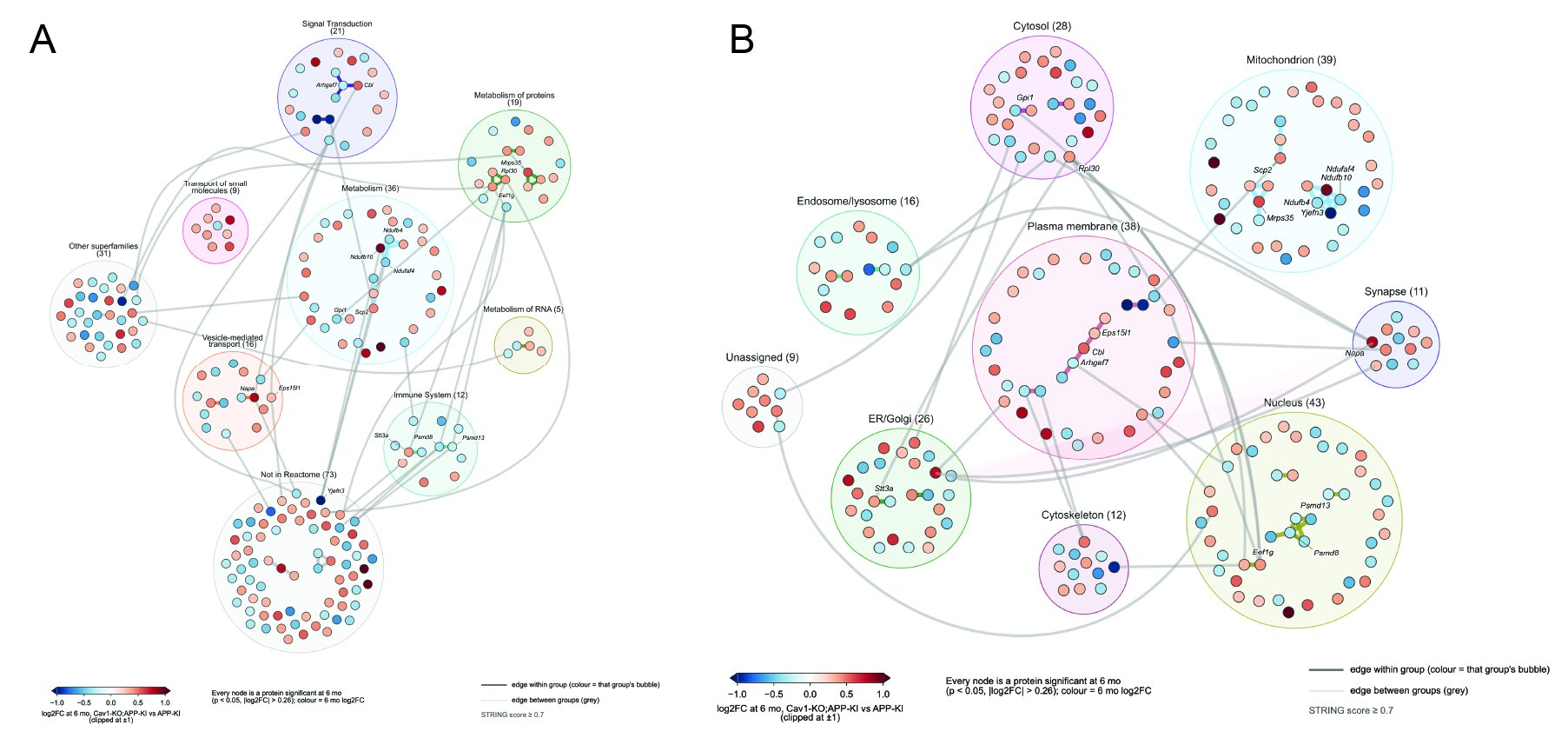

### Supplemental figure 4

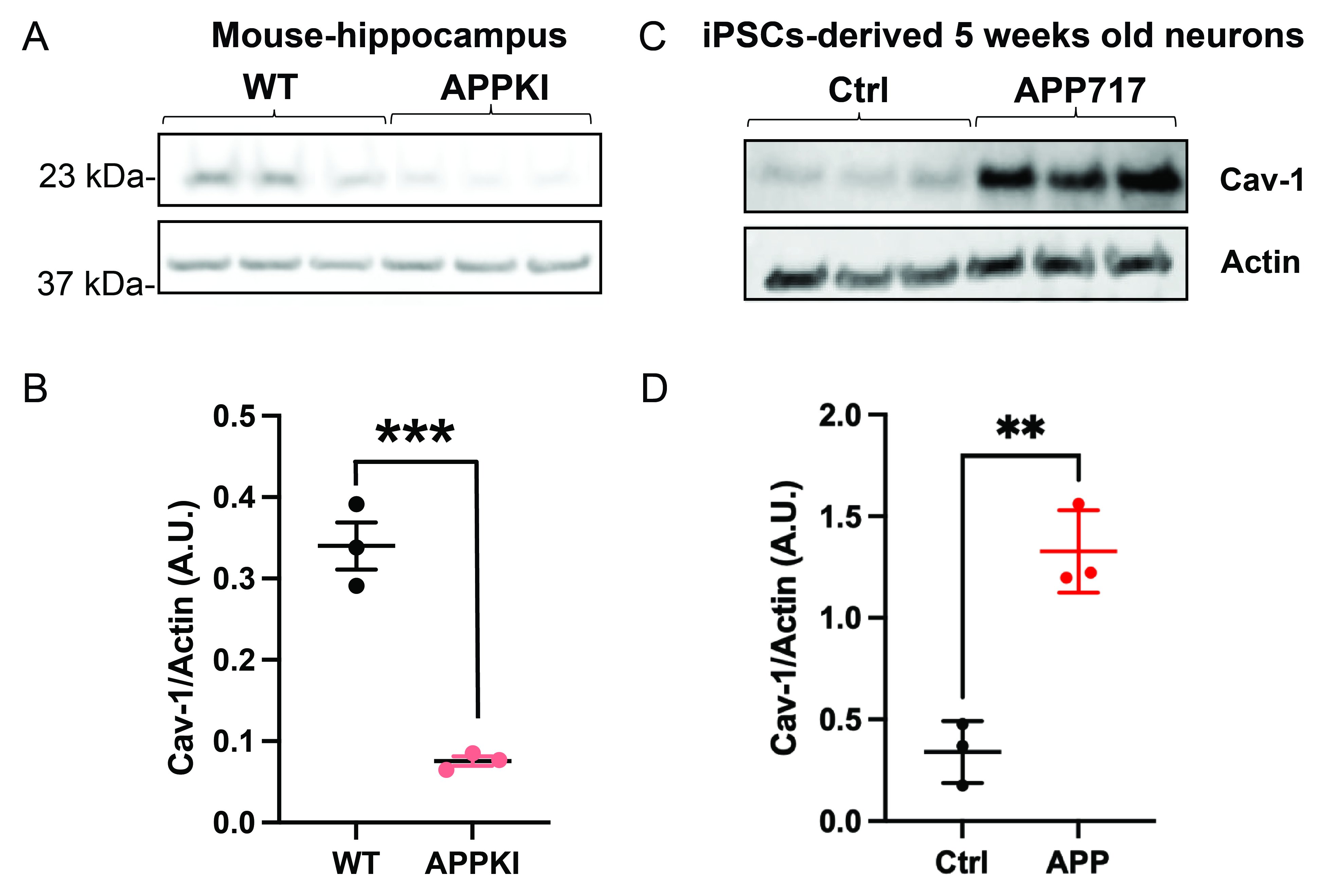
